# Perceiving and Tracking an Ambiguous Motion Grid

**DOI:** 10.64898/2026.12.08.772217

**Authors:** Vasilki Myrodia, Anna Montagnini, Laurent Madelain

## Abstract

During bistable motion perception, the perceived direction changes spontaneously while the visual stimulus remains unchanged. How smooth pursuit accompanies these perceptual changes is less clear. We developed a grid-based variant of the Motion Quartet that supports sustained smooth pursuit during competing horizontal and vertical motion percepts. Across two experiments, we manipulated stimulus aspect ratio and compared perceptual reports with smooth pursuit and saccadic responses. Perceptual and oculomotor responses varied systematically with stimulus geometry, but smooth pursuit exhibited a horizontal preference that was much less pronounced in perceptual reports. Perceptual switching was most frequent near ambiguous stimulus configurations, varied substantially across participants, and decreased with repeated exposure. A Random Forest classifier predicted reported motion direction from smooth pursuit direction and amplitude, with performance largely exceeding a chance-level baseline during perceptually stable periods. Around reports of perceptual reversals, decoding performance transiently approached baseline, alongside a redistribution of horizontal and vertical pursuit. Together, these findings show that smooth pursuit reflects competing perceptual interpretations across time, while exhibiting system-specific directional biases and a transient reconfiguration of its relationship with perceptual state around reported reversals.

## Introduction

Visual perception is an active process in which eye movements play an important role in sampling and processing visual information (Kagan & Burr, 2017; Land, 2006). Perception and eye movements are deeply interconnected, beyond merely sharing a common sensory input. For instance, under specific conditions of visual motion ambiguity, smooth pursuit eye movements can reflect perceived rather than simply physical motion (Anstis & Ito, 2010; Hafed & Krauzlis, 2009; Lisi & Cavanagh, 2024; Madelain & Krauzlis, 2003; Spering & Montagnini, 2011; Stone et al., 2000). Studies using ambiguous and complex motion stimuli have most often revealed close correspondences between perceptual and oculomotor states (Parisot, 2020). For example, with moving plaid stimuli, perceptual and smooth pursuit directional biases were found to be nearly identical, suggesting that perception and pursuit share common stages of motion processing even beyond the early input (Beutter & Stone, 1998). Similarly, both perception and pursuit can integrate local motion signals into a global object-motion estimate, with parallel changes in the two responses even when the physical image motion remains identical (Stone et al., 2000).

However, the relationship between motion perception and smooth pursuit is not necessarily unique and invariant, as perceptual judgments and oculomotor responses can dissociate under certain conditions (Ardasheva & Montagnini, 2026; Spering et al., 2011; Spering & Carrasco, 2015; Spering & Gegenfurtner, 2008; Spering & Montagnini, 2011; Wu et al., 2021). One important property that could differentially constrain perception and pursuit is the directional asymmetry inherent to the spatial organization of the two systems. Specifically, horizontal and vertical pursuit differ in their dynamics, with horizontal pursuit generally exhibiting higher gain, greater stability, and better tracking performance than vertical pursuit (Baloh et al., 1988; Rottach et al., 1996; Ke et al., 2013). It has been proposed that these directional differences arise within a visuomotor system in which visual motion signals are transformed into estimates of target direction and speed to generate pursuit responses (Lisberger, 2010, 2015). Such asymmetries may be particularly relevant when perceptual interpretations involve competing horizontal and vertical motion directions, raising the question of how perceptual and oculomotor contributions can be compared.

Visual perception and eye movements are also dynamic processes, varying in time according to the environment’s properties and also to internal dynamics. Bistable perception of ambiguous stimuli provides a useful framework for investigating perceptual dynamics because perceptual transitions occur without changes in the stimulus configuration (Leopold & Logothetis, 1999; Sterzer et al., 2009). Changes in perceptual experience can thus be dissociated from changes in the physical input, allowing one to study the endogenous processes underlying perceptual changes (Rodríguez-Martínez & Castillo-Parra, 2018). More generally, visual multistable stimuli offer a means to track how perceptual experience emerges and changes over time (Cavanagh, 2024).

The Motion Quartet (MQ) is a useful and elegant bistable stimulus for investigating the relation between motion perception and eye movements, as it generates competing horizontal and vertical motion percepts. The MQ is an ambiguous apparent motion stimulus that consists of two successive configurations, each displaying two spatially separated dots (Gengerelli, 1948; Ramachandran & Anstis, 1983). Depending on the spatial and temporal configuration of the dot pairs, observers report perceiving either horizontal or vertical apparent motion of each dot. Perceptual dominance in the MQ is systematically influenced by the stimulus geometry, i.e. the relative horizontal to vertical distances between the dots, commonly expressed by their aspect ratio (Chaudhuri & Glaser, 1991). MQ perception also exhibits pronounced individual differences in perceptual preference. These biases can persist across repeated measurements while also evolving over time (Wexler, 2018). Perceptual history further influences the interpretation of ambiguous Motion Quartets, such that recent perceptual states might bias subsequent interpretations (Maloney et al., 2005).

Building on this stimulus, we developed a grid-based variant of the ambiguous Motion Quartet, consisting of a regular dot lattice alternating between two configurations, in which each dot can be paired with either its horizontal or its vertical neighbor (see Figure 1d). Whereas the classical Motion Quartet provides relatively sparse and spatially localized motion signals, our Motion Grid distributes multiple local motion signals across the display and was designed to support sustained smooth pursuit both in the horizontal and in the vertical direction. Importantly, this design supports sustained smooth pursuit, allowing one to track the temporal evolution of the perception-action loop under controlled conditions of maximal sensory ambiguity.

**Figure 1:**
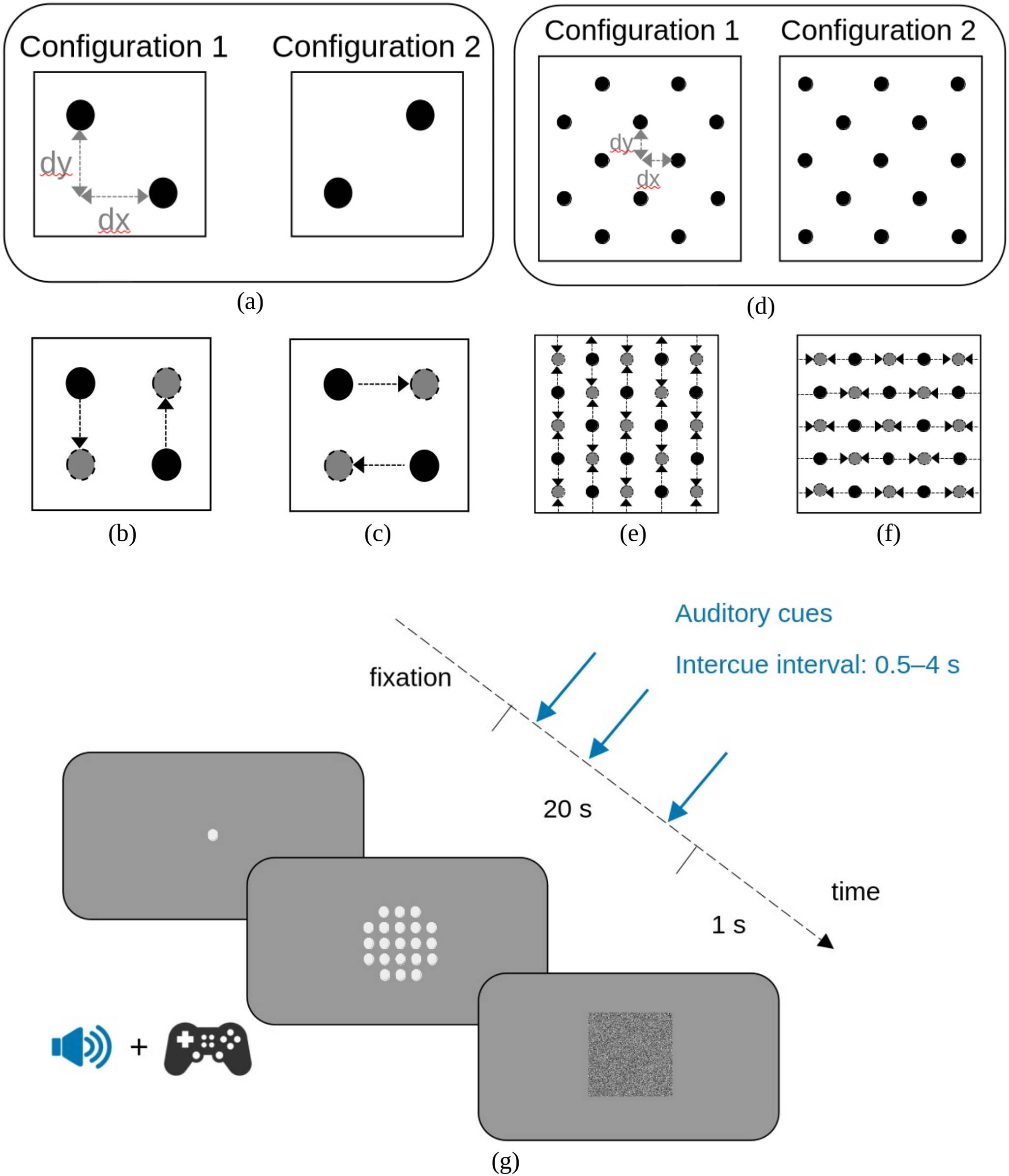
Stimulus and experimental procedure. (a) Motion Quartet stimulus. Two frames are presented in alternation: in Frame 1, two dots appear in opposite corners of a square; in Frame 2, the dots occupy the remaining corners. The successive presentation of the two frames induces apparent motion. (b) Vertical motion percept, favored when dy < dx (ratio > 1). (c) Horizontal motion percept, favored when dx < dy (ratio < 1). (d) Motion Grid stimulus used in the experiment, in which inter-dot distances were systematically manipulated. (e) Vertical motion percept, perceived as either upward or downward. (f) Horizontal motion percept, perceived as either leftward or rightward. (g) Trial structure. Each trial began with a fixation point followed by a 20 s stimulus presentation. In Experiment 1, participants indicated their perceived motion direction (horizontal or vertical) and could communicate a change in their percept at any time during the trial. In Experiment 2, auditory cues were presented at random intervals (0.5–4 s; shown in blue) prompting participants to report their current perceptual interpretation. In both experiments, each Motion Grid presentation was followed by a 1 s noise mask to reduce visual persistence and afterimages.

While eye movements carry information related to perceptual interpretation, extracting the temporal dynamics of perceptual state changes from oculomotor signals remains challenging because of the high dimensionality and temporal complexity of eye-tracking data. Traditional approaches often rely on predefined thresholds or a limited set of manually selected features, which may fail to capture the full structure of continuous gaze behavior. A decoding approach offers an alternative by estimating perceptual state from multivariate patterns of eye movement features and by quantifying how the relationship between oculomotor activity and perceptual state evolves over time. Machine-learning methods have been used to classify attentional states (Vortmann et al., 2021) and recognize activities from eye movement recordings (Bulling et al., 2011). Random Forest classifiers can model nonlinear relationships between multiple features and provide measures of variable importance (Breiman, 2001). This approach is therefore well suited to determining whether smooth pursuit signals contain sufficient information to distinguish between competing perceptual interpretations and to characterizing how this information changes during perceptual transitions.

In the present study, we investigated how oculomotor behavior reflects perceptual dynamics during bistable apparent motion using the Motion Grid paradigm. We first investigated how stimulus ambiguity influenced perceptual and oculomotor responses, systematically manipulating the stimulus aspect ratio. We also examined perceptual switching behavior and compared psychometric and oculometric responses. We then used a Random Forest classifier to determine whether smooth pursuit features could predict the reported perceptual direction at different times relative to the actual report.

Perceptual reports and eye movement behavior varied systematically with stimulus aspect ratio, while oculomotor responses showed an additional horizontal bias. Pursuit-based decoding further revealed changes in the relationship between eye movements and reported perception over time. Decoding performance decreased transiently around reports of perceptual reversals, alongside changes in pursuit direction. Together, these findings show that smooth pursuit carries information about reported perceptual states, while highlighting temporal variations and directional biases in the correspondence between perceptual and oculomotor responses.

## Method

### Participants

Fifteen participants (15 female; mean age = 21.5 years, SD = 2.61 years) with normal or corrected-to-normal vision took part in Experiment 1. Experiment 2 included 25 participants (20 female; mean age = 22.2 years, SD = 3.42 years). All participants were naïve to the purpose of the study. Each participant was involved in only one of the two experiments. All participants provided informed consent prior to the experiment, in accordance with the tenets of the Declaration of Helsinki, and the study was approved by the national ethics committee (CPP VisAct 2022-A01584-39). Participants received financial compensation for their participation.

### Apparatus

Stimuli were displayed on a video monitor (Iiyama HM204DT, 100 Hz, 22 in.) using Psychophysics Toolbox Extensions (PsychToolbox; Brainard, 1997; Pelli, 1997) in Matlab. Participants were seated on an adjustable stool in a dark, quiet room at a viewing distance of 60 cm. Head position was stabilized using a chin and forehead rest, ensuring primary gaze alignment with the screen center. Right eye position was recorded using an SR Research EyeLink 1000+ tower mount system sampling at 2,000 Hz.

### Stimuli

We used a variant of the ambiguous Motion Quartet (MQ) stimulus (Figure 1a). The MQ is a bistable apparent motion stimulus consisting of two alternating frames of two dots (Gengerelli, 1948). In the first frame, one dot appears in the upper-left and the other in the lower-right relative to fixation (Figure 1a). In the second frame, dot positions are swapped, appearing in the upper-right and lower-left locations, respectively. When the two frames are presented in rapid succession, observers perceive apparent motion between corresponding dot positions, either in the vertical or horizontal direction (see illustrative arrows in Figure 1b-c).

The perceived direction of motion can be biased by manipulating the ratio of horizontal to vertical inter-dot distances (dx/dy). When the horizontal distance is smaller than the vertical distance (dx < dy, aspect ratio < 1), perception is biased toward horizontal motion. Conversely, when the vertical distance is smaller than the horizontal distance (dy < dx, aspect ratio > 1), perception is biased toward vertical motion. When dx ≈ dy (aspect ratio ≈ 1), the two motion paths have similar lengths, and perceived motion direction is ambiguous, although the ratio yielding equally frequent horizontal and vertical percepts may vary across observers (Chaudhuri & Glaser, 1991; Tan & Hsieh, 2013).

In the present study, we used a grid-based variant of the MQ stimulus consisting of multiple dots arranged in a regular grid (Figure 1d). The dot grid was presented in the central region of the display under a two-dimensional sigmoid mask, with horizontal and vertical extents at half-maximum of approximately 400 pixels. Dot luminance gradually decreased toward the periphery, and the mask’s extent varied slightly with stimulus aspect ratio. This configuration is characterized by multiple spatially distributed local motion signals, allowing smooth pursuit to be elicited and sustained throughout stimulus presentation. The dot array alternated between two spatial configurations across successive frames. Increasing the aspect ratio increased horizontal spacing and decreased vertical spacing, while maintaining a constant nominal dot density. Stimuli consisted of white dots (0.21° diameter; 7.015 cd/m^2^) on a dark gray background (1.557 cd/m^2^). The two grid configurations alternated continuously, with a nominal duration of 130 ms per configuration and no blank interval between them. Similar to the original Motion Quartet, our Motion Grid is an ambiguous motion stimulus, leading to the percept of either vertical (up/down) or horizontal (right/left) motion (see illustration in Figure 1e-f).

### Procedure

The ratio between horizontal and vertical inter-dot distances varied across trials. In all trials, the motion grid presentation lasted 20 s.

### Experiment 1: Free response task

The experiment was divided into two sessions. The first session consisted of 18 trials using the two extreme ratios (0.67 and 1.5), which respectively biased perception toward horizontal and vertical motion. The second session comprised 45 trials including nine ratios (0.67, 0.72, 0.80, 0.89, 1.00, 1.13, 1.25, 1.37, 1.50).

Participants were instructed to follow the apparent motion of the grid with their eyes and report the perceived direction using a joystick, indicating either horizontal (leftward/rightward) or vertical (upward/downward) motion (Figure 1g). Participants could report perceptual reversals multiple times within a trial whenever their perceived motion direction changed.

### Experiment 2: Auditory-cued response task

The experiment was divided into two sessions. The first session included 90 trials across nine stimulus ratios (0.73, 0.78, 0.84, 0.92, 1.00, 1.09, 1.19, 1.28 and 1.37), ranging from horizontally biased to vertically biased motion perception. At the end of this session, individual perceptual thresholds were estimated and used to define stimulus levels corresponding to 25%, 50%, and 75% of each participant’s psychometric function for motion direction discrimination.

The second session comprised 90 trials. Three stimulus levels (25%, 50%, and 75% direction discrimination threshold) were presented, with the 50% threshold condition occurring twice as often as the other two levels. This design was intended to increase the number of observed perceptual reversals.

Participants were instructed to follow the apparent motion of the grid and report their perceived direction when prompted by an auditory cue, using an intermittent-report procedure similar to that of Mamassian and Goutcher (2005). Auditory cues were presented at variable intervals uniformly sampled between 0.5 and 4 s (Figure 1g, blue color), prompting participants to report their current perceptual interpretation (horizontal or vertical motion) using one of two joystick buttons. If uncertain, participants were instructed to report the direction that appeared dominant at the time of the cue.

In Experiment 1, perceptual reversals were reported continuously as they occurred, whereas in Experiment 2 auditory cues were used to elicit reports at discrete time points. This design choice substantially increased the number of perceptual reports available per participant, which was a key objective of Experiment 2.

## Data analysis

This study investigated the relationship between perceived motion and oculomotor behavior during ambiguous bistable motion perception. Machine-learning approaches have been developed to identify oculomotor events in eye-tracking recordings (Zemblys et al., 2018). Eye movement data were preprocessed to remove blinks, and smooth pursuit segments and saccades were identified using a combination of a one-dimensional convolutional neural network (1D-CNN) and a bidirectional long short-term memory (BLSTM) network (Startsev et al., 2019).

Both smooth pursuit and saccades were considered in the global analysis of oculomotor behavior across stimulus conditions. The subsequent dynamic classification analysis focused specifically on smooth pursuit, as participants were instructed to continuously track the perceived motion of the dots and pursuit therefore provided the oculomotor measure most directly related to the primary question of the study.

Perceptual psychometric functions were constructed from the estimated duration of horizontal reports divided by the summed estimated durations of horizontal and vertical reports. Oculometric functions were constructed separately for smooth pursuit and saccades by dividing horizontal movement duration by the summed horizontal and vertical movement durations. These proportions were computed for each participant and stimulus ratio.

Psychometric and oculometric functions were fitted to the data using a three-parameter logistic psychometric function (slope, point of subjective equality (PSE), and lapse rate). The model was fitted separately for each participant and each response modality (smooth pursuit, saccades, and perceptual reports). Fits were obtained using nonlinear least-squares optimization applied to the relationship between stimulus ratio and the proportion of horizontal response duration.

From the fitted functions, slope and the PSE were extracted for subsequent analyses. Outliers were identified using squared Mahalanobis distances, calculated separately for paired perceptual and pursuit PSEs and for paired slopes. Participants were retained only if both distances were below the 97.5th percentile of a chi-square distribution with two degrees of freedom. The procedure was repeated until the retained sample remained unchanged, with a maximum of 20 iterations. This procedure excluded five of the 25 participants, leaving 20 participants for the correlation analyses. Finally, we quantified the relationship between perceptual and oculomotor measures by computing correlations between the corresponding PSE and slope parameters across participants.

Percept durations were estimated from consecutive reports of the same motion direction within each trial. A change in reported direction marked the end of one estimated percept duration and the beginning of the next. The first duration was measured from the first report, and the last was terminated at the last report. Median estimated percept durations were calculated separately for each participant and stimulus ratio. In Experiment 2, reports were collected intermittently in response to auditory cues, so perceptual transitions occurring between reports could not be precisely timed.

To characterize the relationship between stimulus ambiguity and perceptual stability, we modeled the probability of a change in reported direction between consecutive reports using a mixed-effects logistic regression. Stimulus ratio, centered on 1, and its squared value were included as fixed effects, with participant-specific random intercepts and random slopes for both terms. The model was fitted using maximum likelihood with the Laplace approximation. To assess individual differences in the effects of stimulus ratio, we compared models with participant-specific random intercepts only, random intercepts and linear slopes, and random intercepts with both linear and quadratic slopes. All models used the same observations and fixed effects. Model comparisons used BIC and approximate likelihood-ratio tests.

The following dynamic classification analyses were restricted to Experiment 2, which provided a larger number of perceptual reports. To examine how pursuit-based predictive information about the perceptual report evolved over time, we applied a non-overlapping sliding window analysis to smooth pursuit data. A 200 ms window was moved across the time series, from 10 s before to 10 s after each perceptual report.

For each 200-ms window relative to the perceptual report, each smooth pursuit segment intersecting that window contributed one observation, described by its direction and amplitude. The target was the horizontal or vertical percept reported at the reference response. Observations were pooled across participants, and a separate classifier was fitted at each temporal position. Performance was evaluated using ten-fold stratified group cross-validation (StratifiedGroupKFold, shuffle=True, random_state=42). Groups corresponded to individual trials within participant and session, ensuring that observations from the same trial never appeared in both training and test sets within a fold. The procedure approximately preserved class proportions across folds. Each model was trained on nine folds and evaluated on the remaining fold.

Classification was performed using a Random Forest classifier (Breiman, 2001) with RandomForestClassifier from the Python scikit-learn library. Each forest comprised 100 decision trees trained on bootstrap samples of the training observations, with entropy as the splitting criterion. The main settings were max_features=’sqrt’, max_depth=None, min_samples_split=2, and min_samples_leaf=1. No class weighting, feature scaling, or automated hyperparameter search was applied in this analysis. The random seed was fixed at 42. Predictions were obtained by selecting the class with the highest probability after averaging class probabilities across trees. For each cross-validation fold, performance was compared with a DummyClassifier using strategy=’uniform’ and random_state=42. This baseline assigned horizontal and vertical labels with equal probability, independently of the pursuit features, and was evaluated on the same held-out observations as the Random Forest.

Several oculomotor features were initially evaluated as potential predictors of the perceptual report, including smooth pursuit direction, amplitude and velocity. Pursuit direction was calculated as atan2(Δy, Δx), expressed in degrees, using the displacement (Δx, Δy) between the initial and final eye positions of each segment within the analysis window. This angle was entered directly as a numerical predictor. Pursuit amplitude was defined as the Euclidean distance between the initial and final eye positions of each smooth pursuit segment within a 200-ms analysis window. Velocity was calculated by dividing this displacement by the duration of that segment. Feature importance analysis was used to quantify the relative contribution of each candidate feature to perceptual direction classification. Pursuit direction showed the highest importance score (0.397), followed by amplitude (0.302) and velocity (0.300). Amplitude and velocity were positively correlated within participants (median Pearson’s r = 0.574, range = 0.303–0.695). Classification performance was quantified using macro-F1, the equally weighted mean of the F1 scores for horizontal and vertical reports. Each class-specific F1 score combines precision and recall as their harmonic mean. An additional comparison using identical trial-grouped ten-fold cross-validation splits showed that adding velocity increased the mean macro-F1 score across time windows from 0.635 to 0.647. Velocity therefore provided a modest incremental improvement. The main analyses reported here used pursuit direction and amplitude.

Classification was performed separately for all report-centered observations (All), observations associated with reports differing from the preceding report within the same trial (Switches), and observations without an identified report change (No switches). Separate classifiers were trained and evaluated within each condition using the same cross-validation procedure. These categories describe changes between successive reports; they do not establish whether a perceptual transition occurred within a particular 200-ms window.

At each temporal position, scores were calculated on the held-out observations of each fold and summarized by their mean and standard deviation across the ten folds. Scores were plotted at the midpoint of each analysis window relative to the perceptual report.

To characterize changes in pursuit direction around perceptual reports, smooth pursuit direction was classified into three categories based on the angular orientation of the eye movement vector: horizontal (H: within ±30° from the horizontal meridian), vertical (V: within ±30° from the vertical meridian), and oblique (O: within ±15° from either one of the diagonals). For each trial, we quantified the normalized duration of each pursuit direction category over time relative to the perceptual response.

## Results

We first compared perceptual and oculomotor responses across stimulus ratios in Experiment 1 and Experiment 2. We then examined perceptual dynamics and the relationship between smooth pursuit and reported perception in Experiment 2.

Representative examples of smooth pursuit and perceptual reports are shown in Figure 2c-d. In a trial from Session 2 (individualized ratio = 1.15), both smooth pursuit and perceptual reports predominantly reflected vertical motion (Figure 2c). In contrast, in a trial from Session 1 (ratio = 1.00), both horizontal and vertical motion were observed in smooth pursuit and perceptual reports within the same trial, illustrating the bistable nature of the stimulus (Figure 2d).

**Figure 2:**
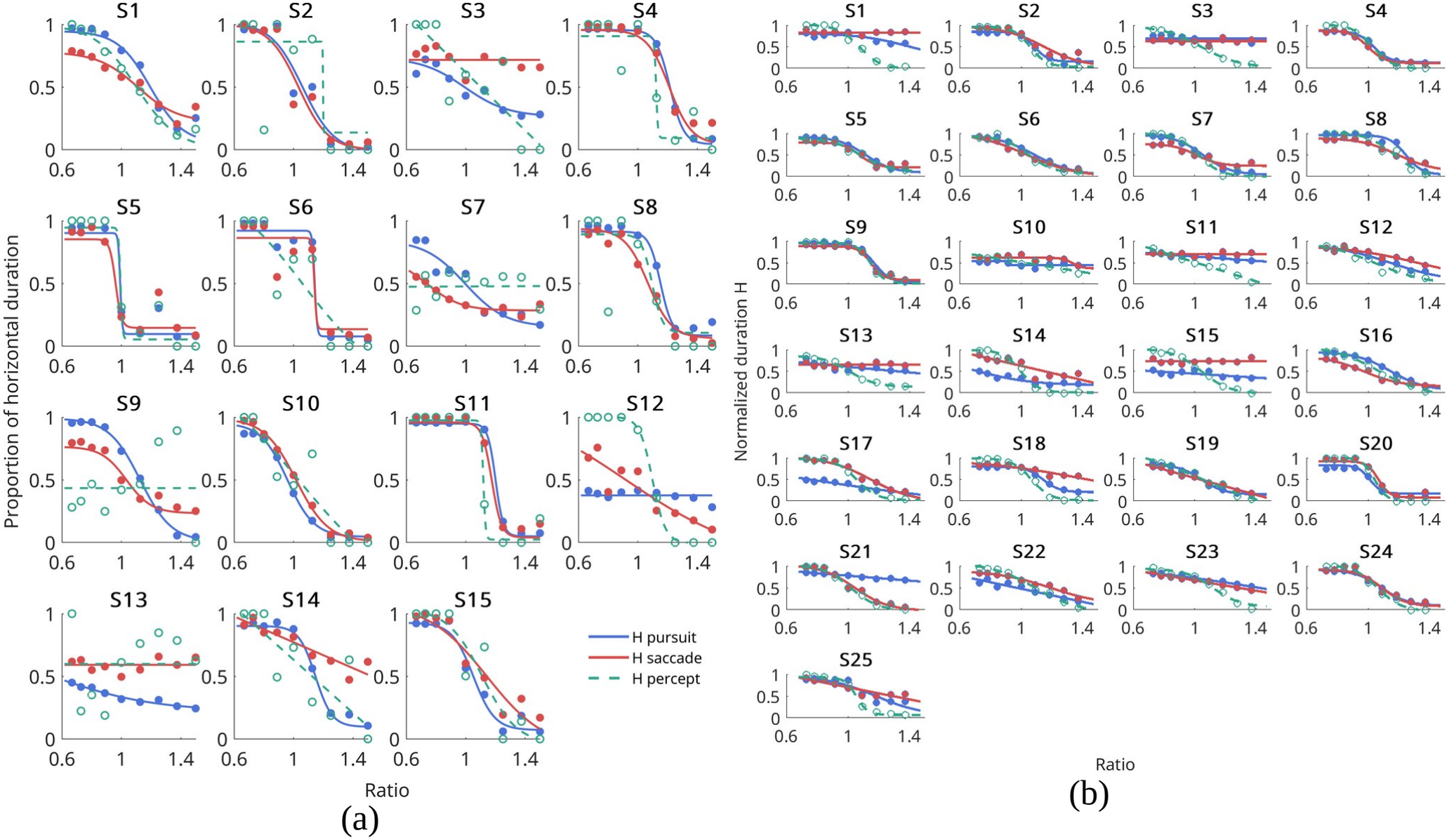
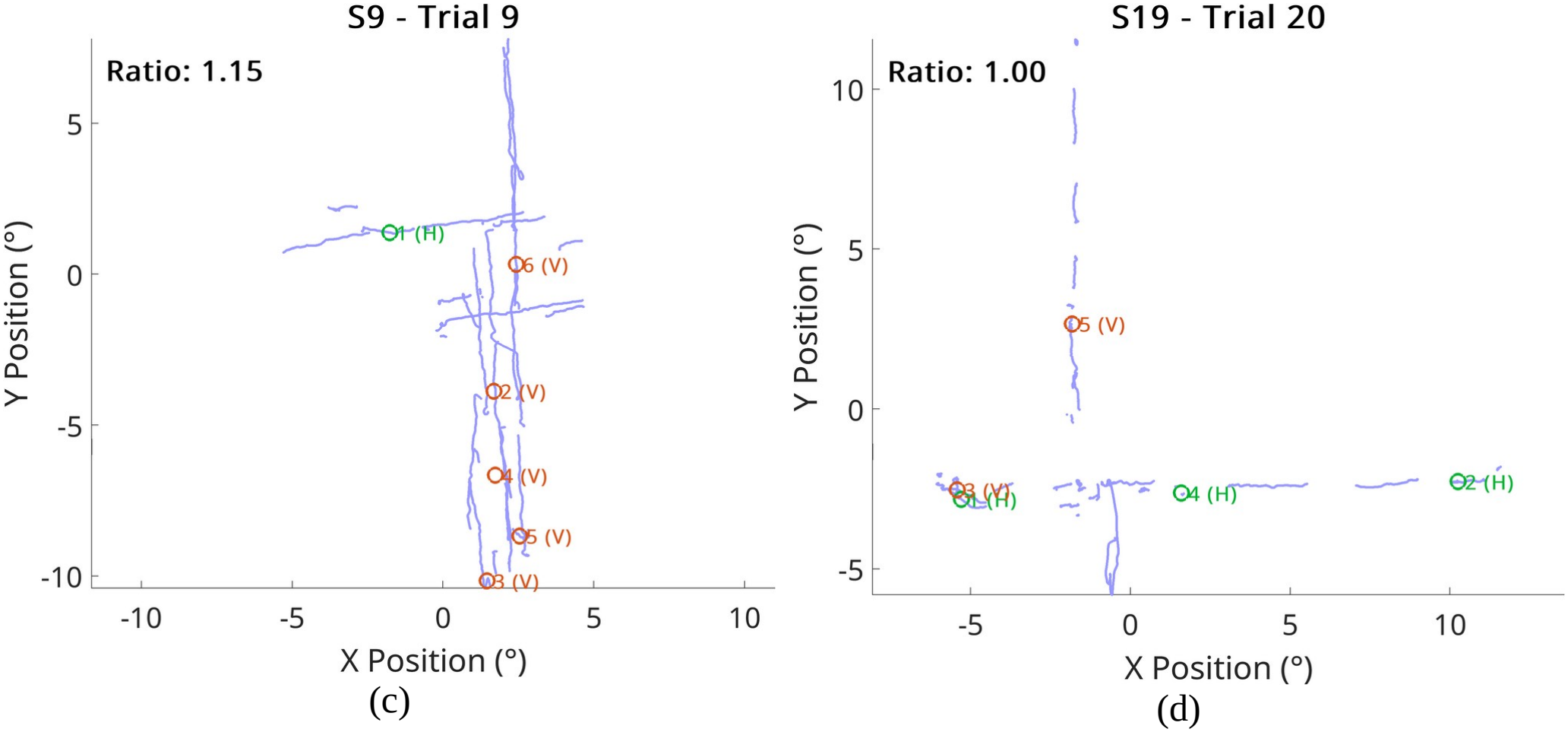
(a) Experiment 1: Psychometric functions relating stimulus ratio to the proportion of horizontal responses for smooth pursuit, saccades, and perceptual reports. Sigmoid fits are shown for each participant based on response proportions. (b) Experiment 2: Psychometric functions constructed as in Experiment 1, showing the relationship between stimulus ratio and horizontal responses for smooth pursuit, saccades, and perception. (c) Example smooth pursuit traces from a single trial of a representative participant at a stimulus ratio greater than 1 (vertical bias). Perceptual reports (“H” in green; “V” in orange) are indicated at the corresponding gaze positions. (d) Example smooth pursuit trace for a single trial of a representative participant with a stimulus ratio close to 1 (maximal ambiguity).

At the behavioral level, we observed a dissociation between perceptual reports and oculomotor responses. Participants’ subjective reports were relatively balanced between horizontal and vertical interpretations. In contrast, both smooth pursuit and saccadic responses exhibited a significant horizontal bias, with longer durations for horizontal than vertical movements (paired-sample t-tests; 25 participants; both p < 0.01). Bonferroni correction was applied across the two oculomotor comparisons (horizontal versus vertical duration for smooth pursuit and for saccades), yielding a significance threshold of α = 0.025.

We then examined how perceptual and oculomotor responses varied with stimulus ratio. For both experiments, perceptual reports, smooth pursuit, and saccades showed a systematic transition from horizontal to vertical responses as the stimulus ratio increased from below to above 1 ( Figure 2a-b). Psychometric and oculometric functions showed similar points of subjective equality (PSE), indicating a close correspondence between perceptual interpretation and eye movement behavior.

To quantify the relationship between perceptual and oculomotor measures, we compared psychometric parameters derived from perceptual reports and smooth pursuit (Figure 3a-b). Among the 20 participants retained for the correlation analyses, no significant correlation was observed between the PSE estimated from smooth pursuit and the perceptual PSE (r = 0.41, p = 0.075). Furthermore, most data points lay above the identity line, indicating that oculometric PSEs were generally higher than perceptual PSEs. Perceptual PSEs were clustered within a relatively narrow range, which may have limited the sensitivity of the correlation analysis. In contrast, psychometric slopes derived from smooth pursuit and perceptual reports were significantly correlated (r = 0.48, p = 0.032), indicating that participants with steeper perceptual functions tended to have steeper oculometric functions.

**Figure 3:**
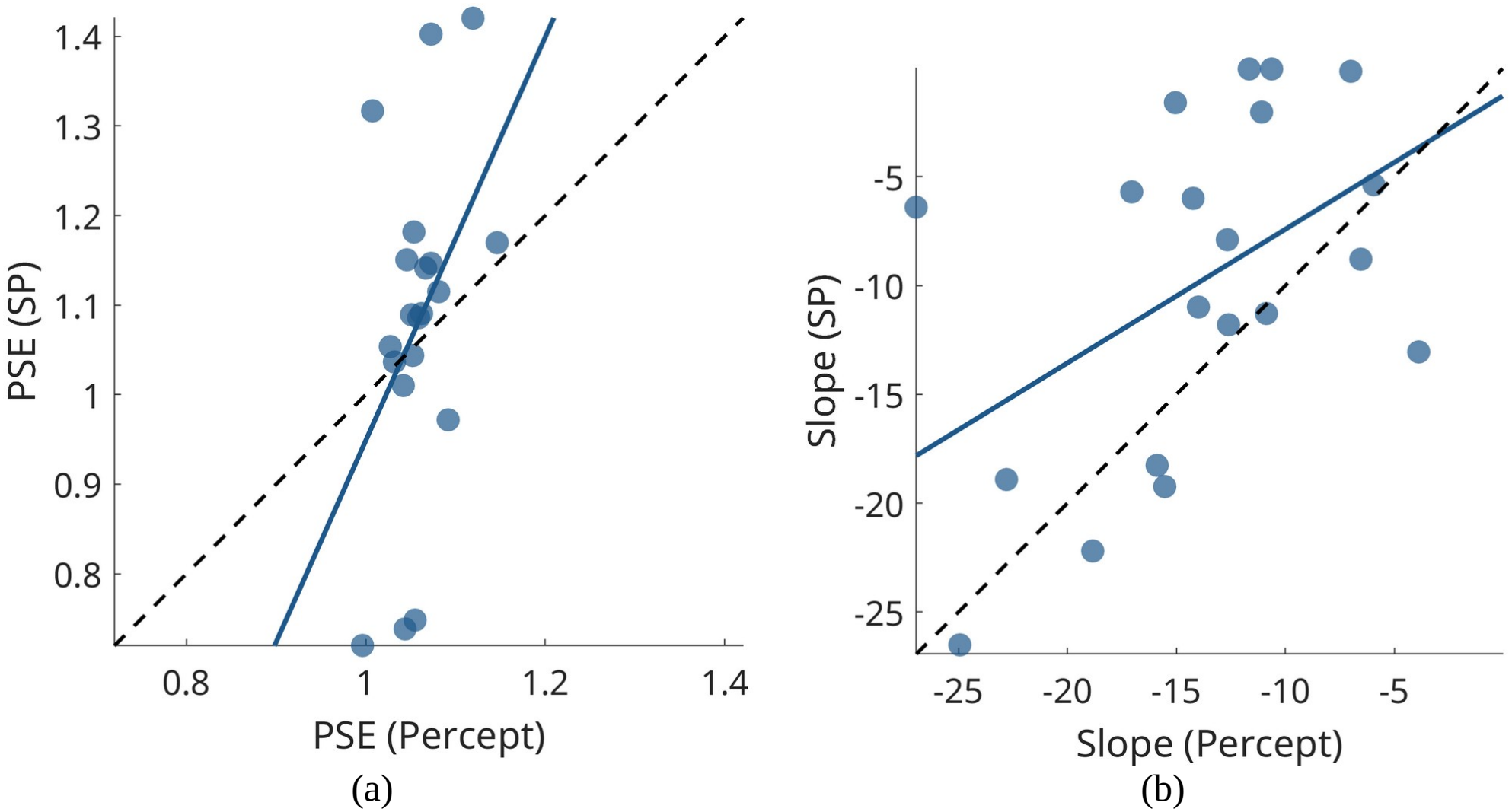
Experiment 2. (a) Correlation between the individual points of subjective equality (PSE) derived from smooth pursuit (SP) and perceptual reports. (b) Correlation between the slopes of individual oculometric and psychometric curves. Outliers were excluded using the Mahalanobis-distance procedure described in the Methods. Both correlations were calculated using the same 20 retained participants.

We next examined perceptual dynamics as a function of stimulus ambiguity. A repeated-measures ANOVA on median estimated percept duration revealed a significant effect of stimulus ratio (F(8, 192) = 23.00, p < 0.001). Estimated percept durations were shorter near the central stimulus ratios: the mean of participants’ median durations was 6.32 s at ratio 1.00 and 6.52 s at ratio 1.09, compared with 13.04 s and 13.20 s at the extreme ratios of 0.73 and 1.37, respectively. Consistent with this finding, the number of perceptual switches per trial increased near ratios for which horizontal and vertical percepts were equally likely (Figure 4a). This ambiguity-dependent modulation of switching rate was also apparent when considering the distribution of switches’ occurrence number across stimulus ratios (Figure 4b). Despite the individualized stimulus selection emphasizing perceptual ambiguity in Session 2, switch rates remained comparable to those observed in Session 1. A linear mixed-effects analysis with subject as a random factor failed to detect a significant effect of session on switch rate (F(1,48) = 0.03, p = 0.86). We reasoned that the absence of an increase in switching rate in Session 2 may therefore reflect an exposure-dependent stabilization of perceptual dynamics, potentially counteracting the effect of presenting stimuli closer to each participant’s ambiguity threshold. This possibility is supported by the evolution of switching rate across repeated presentations described below.

**Figure 4:**
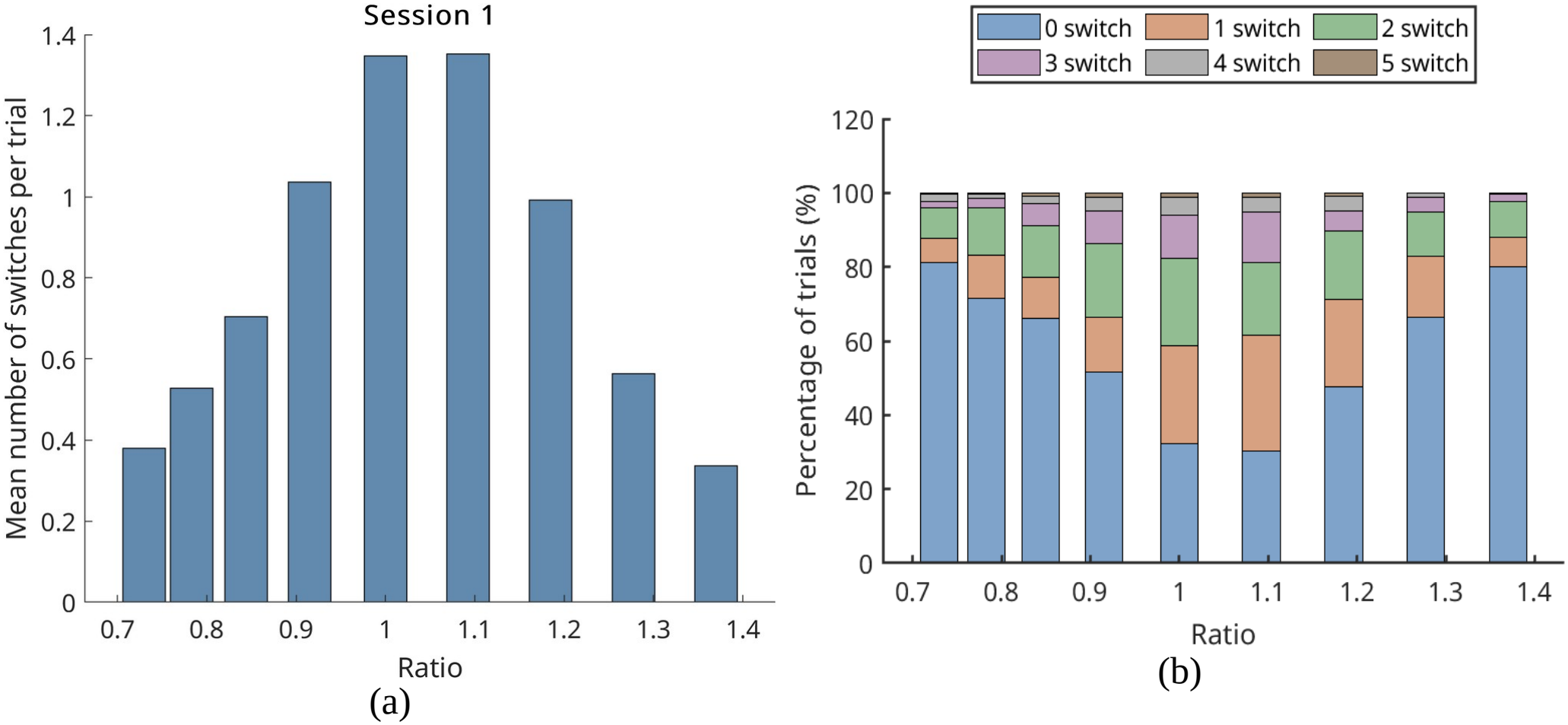
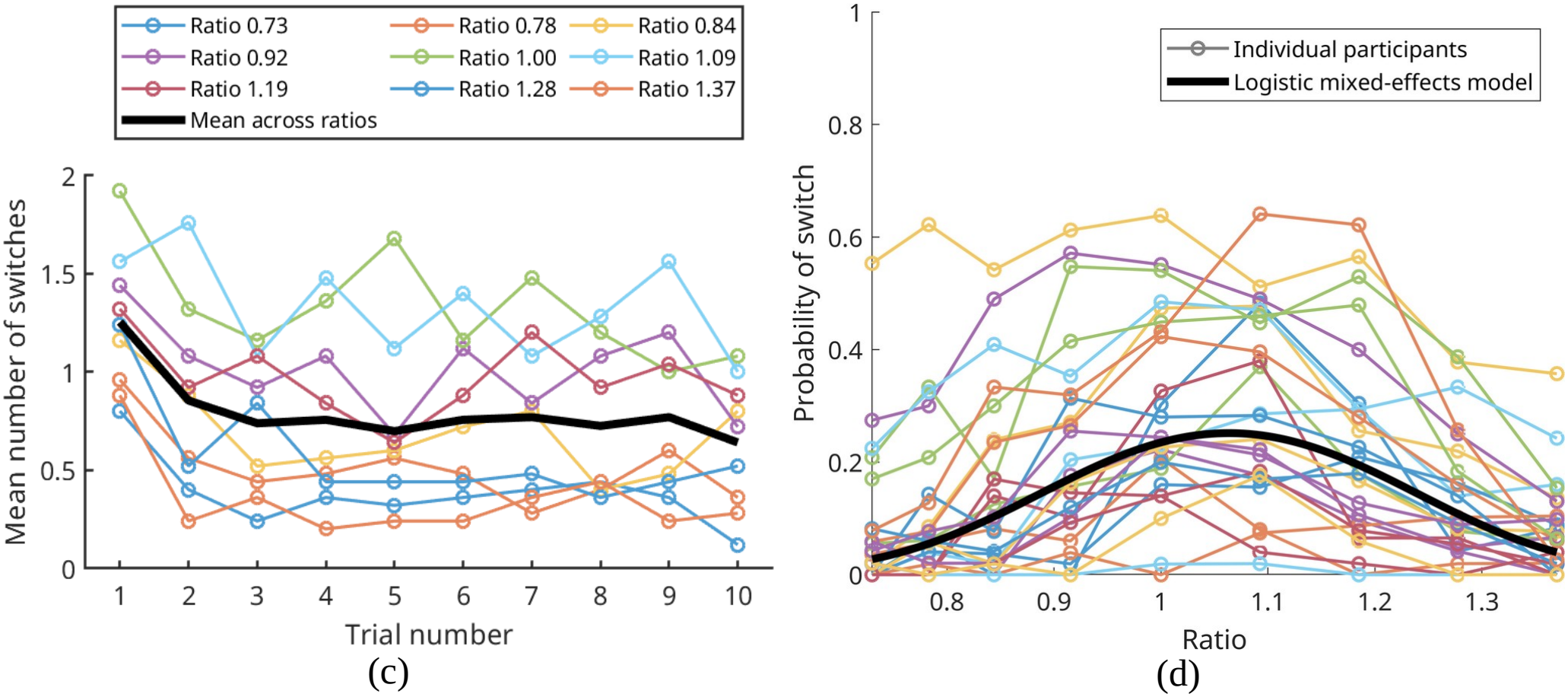
(a) Mean number of perceptual switches per trial as a function of stimulus ratio in Session 1 of Experiment 2. (b) Percentage of trials containing zero, one, two, or more reported perceptual switches, as a function of stimulus ratio, averaged across participants. (c) Mean number of perceptual switches per trial as a function of exposure repetition. Each trial presents a single stimulus ratio, and repetition number indicates the first through tenth presentation of that ratio. (d) Probability of a change in reported direction between consecutive reports as a function of stimulus ratio. Individual lines represent participants, and the solid curve shows predictions based on the fixed effects of the mixed-effects logistic regression.

To examine how switching behavior evolved with repeated exposure to the same stimulus, we analyzed switch frequency as a function of trial number, where trial number reflected the order of repeated presentations of each ratio (1–10) (Figure 4c). For each ratio, switch counts were computed per subject and trial, and then averaged across subjects to obtain mean switching trajectories over repetitions. Switching frequency was highest during the first presentation and decreased markedly by the second exposure, after which it remained comparatively stable across subsequent repetitions. This pattern suggests that repeated exposure is associated with greater perceptual stability. Such stabilization may help explain, at least in part, why the individualized stimulus selection in Session 2 did not produce the anticipated increase in observed switching.

A mixed-effects logistic regression revealed a negative quadratic effect of stimulus ratio on the probability of a perceptual switch between consecutive reports (β = −22.25, SE = 1.96, p < 0.001), indicating an inverted U-shaped relationship between stimulus ratio and switching probability. The linear effect was positive (β = 2.82, SE = 0.46, p < 0.001), with the fitted fixed-effects curve reaching its maximum at a stimulus ratio of approximately 1.06. These results indicate that switching was most likely near ambiguous stimulus configurations.

Critically, a logistic mixed-effects model allowing participant-specific slopes for stimulus ratio fit the data better than one with random intercepts alone (approximate χ^2^(2) = 55.82, p < 0.001), with BIC decreasing from 8156.8 to 8119.5. Allowing the quadratic effect to vary across participants as well further improved model fit relative to the random-linear model (approximate χ^2^(3) = 41.92, p < 0.001), with BIC decreasing from 8119.5 to 8105.5. Thus, allowing both the linear and quadratic effects of stimulus ratio to vary across participants improved model fit, indicating individual differences in the relationship between stimulus ratio and switching probability. Figure 4d shows the observed proportions and model predictions on the probability scale.

In Experiment 2, we also examined reaction times, defined as the interval between the auditory cue and the participant’s perceptual response. Across all responses, reaction times averaged 680.7 ± 406.9 ms (mean ± SD). Responses to the first beep of each trial were faster than responses to subsequent beeps (631.8 ± 391.3 ms vs. 690.7 ± 409.4 ms, respectively; β = 57.6 ms, SE = 5.2, t = 11.10, p <.001). Reaction times decreased with increasing distance from the maximally ambiguous ratio of 1 (linear mixed-effects model: β = −166.9, SE = 29.3, t = −5.69, p <.001), indicating faster responses for less ambiguous stimuli.

Decoding reported motion direction from smooth pursuit direction and amplitude revealed distinct temporal profiles across report-change conditions (Figure 5). In the All condition (blue), decoding performance exhibited a relatively smooth increase around the time of the perceptual report, without a pronounced pre-response modulation. In the No switches condition (green), decoding performance showed a smaller pre-report fluctuation and remained above the random-prediction baseline. In the Switches condition (red), decoding performance showed a transient decrease, reaching a local minimum approximately 1.5 s before the perceptual report (macro-F1 = 0.506; random-prediction baseline = 0.505), before increasing toward report onset. Around perceptual transitions, oculomotor activity may no longer be clearly aligned with the preceding percept while not yet being fully aligned with the upcoming percept, potentially producing greater overlap between the two states in the oculomotor feature space. This interpretation is consistent with a transient reconfiguration of the relationship between smooth pursuit and reported perception. However, because perceptual reports were prompted by an auditory cue, the present paradigm does not allow us to determine the precise temporal order between the perceptual transition itself and the observed modulation of pursuit-based decoding performance.

**Figure 5:**
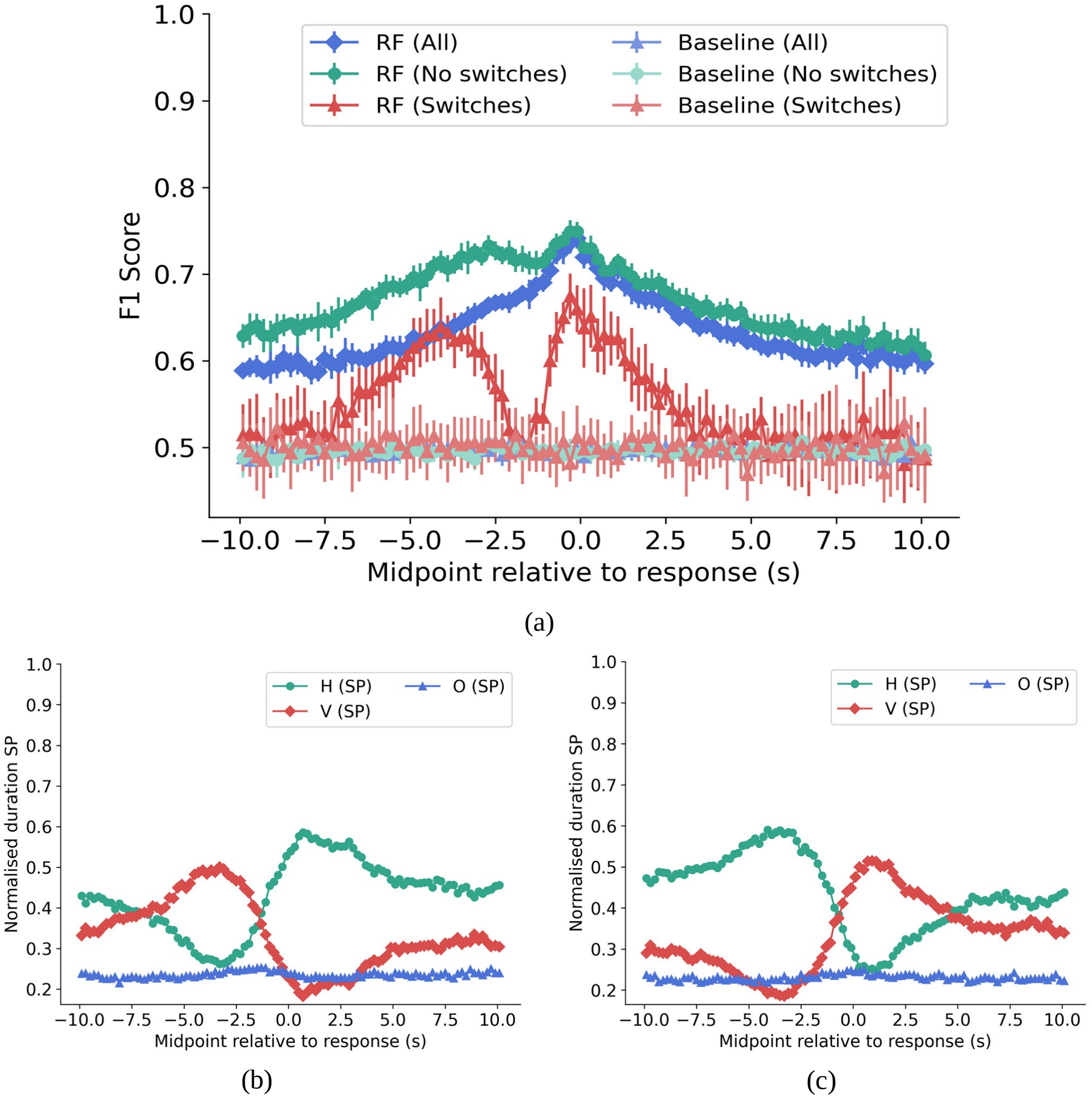
(a) Time course of Random Forest classification performance (macro-F1 score) for predicting reported motion direction from smooth pursuit direction and amplitude. Results are shown for all report-centered observations (All), observations without an identified report change (No switches), and observations associated with a change from the preceding report (Switches). Time zero denotes the perceptual response, and points are plotted at the midpoints of 200-ms analysis windows. Points and error bars represent the mean macro-F1 and standard deviation across the ten cross-validation folds. Performance peaks around the time of the response for all conditions, while the Switches condition shows a transient decrease toward the random-prediction baseline, with a local minimum approximately 1.5 s before the response. (b) Normalized smooth pursuit duration as a function of time relative to the perceptual response for trials with perceptual switches leading to horizontal reports. Each curve represents the proportion of time spent during each smooth pursuit direction category (horizontal, vertical, or oblique) within the analysis window preceding and following the perceptual report. The gradual changes in pursuit duration before the response reveal a progressive reorganization of eye movement direction, with a decrease in the vertical component and an increase in the horizontal component occurring around the transition. (c) Same analysis for trials with perceptual switches resulting in vertical reports. The duration of horizontal, vertical, and oblique pursuit components shows a corresponding redistribution before the perceptual response, indicating that smooth pursuit direction begins to change prior to the perceptual report.

In the All and No switches conditions, mean classification performance remained above the random-prediction baseline throughout the analyzed interval, including several seconds before the perceptual report. This suggests that smooth pursuit contains information about the observer’s reported perceptual state before an explicit response is given. Because responses were prompted by auditory cues, however, this finding does not imply that pursuit anticipated a perceptual change. Such sustained decoding performance may reflect the relative stability of perceptual states over time, particularly in the No switches condition. Whether the overall horizontal bias observed in smooth pursuit contributed to this performance remains to be determined.

We next examined the time courses of horizontal, vertical, and oblique pursuit around reports of perceptual changes (Figure 5b-c).

In trials with switches leading to horizontal perceptual reports (Figure 5b), the distribution of pursuit directions progressively shifted before the response. The horizontal pursuit component initially decreased, reaching its minimum 3.5 s before the response, and then increased before response onset. In contrast, the vertical component initially increased, reaching its maximum 3.7 s before the response, and then decreased. The oblique component remained relatively stable throughout this period. At the group level, these changes show a progressive redistribution of pursuit directions before the perceptual report.

A similar reorganization was observed for switches leading to vertical reports (Figure 5c), with a progressive increase in the vertical pursuit component and a corresponding decrease in the horizontal component preceding the perceptual response. Importantly, the timing of this redistribution differed depending on the transition type. We defined the crossing time as the time at which the pursuit component corresponding to the upcoming percept exceeded the component corresponding to the preceding percept. This crossing occurred earlier for vertical-to-horizontal switches (approximately 1.38 s before the response) than for horizontal-to-vertical switches (approximately 0.67 s before the response). However, this difference in crossing time should be interpreted cautiously, as it may partly reflect the pre-existing asymmetry between horizontal and vertical pursuit responses, including the horizontal oculomotor bias observed independently of perceptual transitions.

This period of pursuit reorganization coincided with the transient decrease in classification performance observed during switch trials, suggesting that the reduction in decoding accuracy may reflect changes in oculomotor activity associated with perceptual switches.

## Discussion

The present study investigated the relationship between perceptual interpretation and oculomotor behavior during ambiguous, bistable apparent motion using a grid-based variant of the Motion Quartet. Manipulating the horizontal to vertical inter-dot distance ratio produced the expected transition between predominantly vertical and predominantly horizontal percepts, confirming that the Motion Grid geometry reliably biased the perceptual interpretation. Consistent with the perceptual reports, the dominant direction of smooth pursuit eye movements varied systematically with the grid’s aspect ratio. Together, these findings establish the Motion Grid as a suitable paradigm for investigating the interaction between perceptual dynamics and continuous oculomotor behavior.

A central finding of this study is that smooth pursuit direction was systematically related to perceptual interpretation during ambiguous motion viewing. Psychometric functions derived from pursuit responses (oculometric curves) showed transition profiles comparable to those obtained from perceptual reports, and individual differences in sensitivity to stimulus ratio were correlated across perceptual and pursuit measures. This correlation was nevertheless weak for the point of subjective equality (PSE). Although pursuit and perceptual PSEs showed a positive association, their correlation did not reach statistical significance. This result should be interpreted cautiously given the relatively narrow range of perceptual PSE values across participants. Across participants, oculometric PSEs showed greater dispersion (range: 0.720–1.421; SD = 0.190) than perceptual PSEs (range: 0.997– 1.146; SD = 0.034) (Figure 3a). These observations suggest that, despite a shared sensitivity to stimulus ambiguity, the balance between horizontal and vertical responses may be additionally influenced by oculomotor-specific factors.

The horizontal predominance of oculomotor responses provides a possible link with the directional asymmetries described in the Introduction. Previous studies have reported higher gain or smoother tracking for horizontal than vertical pursuit (Ke et al., 2013; Rottach et al., 1996), and greater horizontal tracking precision has also been observed during coordinated eye and hand movements (Danion et al., 2021). In our task, directional asymmetry was expressed in the duration of oculomotor responses: horizontal pursuit occupied more time than vertical pursuit during ambiguous bistable stimulation, whereas perceptual reports showed no comparable overall preference. This extends the question of directional asymmetry to the temporal predominance of competing pursuit directions. However, longer horizontal pursuit duration does not by itself demonstrate greater stability of the horizontal percept, and our data do not establish whether this predominance arises from the mechanisms responsible for directional differences in tracking performance.

Studies using the double-drift illusion illustrate that the relationship between perception and eye movements depends on the oculomotor response examined. Lisi and Cavanagh (2015) found that visually guided saccades targeted locations along the physical rather than the perceived trajectory. In contrast, Maechler et al. (2021) showed that smooth pursuit of the inferred midpoint between two double-drift stimuli followed the illusory trajectory. Lisi and Cavanagh (2024) subsequently found similar directional biases in perceptual judgments and early postsaccadic pursuit, whereas the effect on saccade landing positions was substantially smaller. These findings show that pursuit can reflect perceived motion even when saccadic localization differs from perception.

More directly relevant to perceptual transitions, Madelain and Krauzlis (2003) demonstrated a close temporal correspondence between voluntary reversals of perceived apparent motion and reversals of smooth pursuit. Our results build on this work by examining spontaneous alternations between horizontal and vertical perceptual interpretations of an ambiguous Motion Grid, without changes in the external stimulus configuration. Pursuit direction changed around reports of perceptual reversals, accompanied by a transient decrease in pursuit-based decoding performance. These findings support a relationship between pursuit and changing perceptual interpretations, while showing that the correspondence varies over time. Because reports were prompted by auditory cues, however, our data do not establish the precise timing of pursuit changes relative to the perceptual transitions themselves.

Perceptual dynamics were shaped not only by stimulus ambiguity but also by pronounced inter-individual differences. Switching probability followed on average an inverted-U relationship with stimulus ratio, increasing as the horizontal and vertical interpretations approached similar perceptual strength. This pattern is consistent with classical accounts of bistable perception, in which competing interpretations become less stable when neither one has a strong advantage over the other (Blake & Logothetis, 2002). Importantly, however, the effect of stimulus aspect ratio varied substantially across observers. Allowing the quadratic modulation of switching probability to vary across participants markedly improved model fit, indicating that the curvature of the ratio–switching relationship differed across observers. Switching behavior therefore appears to reflect an observer-specific signature superimposed on the influence of the stimulus.

Switching rate also decreased across repeated presentations of the same stimulus configuration, suggesting an exposure-related stabilization of perceptual dynamics. This pattern is compatible with an influence of perceptual history, although the present analysis does not isolate the contribution of previous perceptual interpretations from other effects of repeated exposure.

Beyond the global relationship between perception and oculomotor behavior, our decoding analysis showed that smooth pursuit features carried information about reported perceptual direction across time. Mean performance always remained above the random-prediction baseline in the All and No switches conditions. In the Switches condition, performance decreased toward baseline, reaching a local minimum approximately 1.5 s before the report, before recovering toward report onset. This pattern indicates that the relationship between pursuit features and reported perceptual direction varied around reports of perceptual changes. Because perceptual states were sampled intermittently, these results do not establish the observer’s perceptual state at every moment between reports.

At the population level, pursuit direction changed progressively around reports of perceptual reversals, although this pattern could partly reflect variability in transition timing across trials. The horizontal and vertical pursuit components crossed approximately 1.38 s before vertical-to-horizontal reports, compared with 0.67 s before horizontal-to-vertical reports (Figure 5b-c). One possible explanation is that the pre-existing horizontal pursuit bias shifts the point at which the two components become equal: a horizontal predominance could favor an earlier crossing toward horizontal pursuit and a later crossing toward vertical pursuit, even without a difference in the underlying transition speed. These crossing times therefore describe an asymmetry in the report-aligned pursuit signals, rather than establishing faster perceptual transitions toward horizontal motion. Finally, because reports were prompted by auditory cues, they also cannot establish the timing of pursuit changes relative to the perceptual transitions themselves.

Several methodological considerations should be acknowledged when interpreting the temporal relationship between perception and smooth pursuit. Although similar perceptual and oculomotor patterns were observed in both experiments, the potential contribution of auditory cues to the temporal dynamics observed in Experiment 2 remains uncertain. In Experiment 2, percept durations were estimated from intermittent reports and therefore do not provide exact measurements of perceptual dominance durations. Multiple perceptual transitions could occur between consecutive reports without being detected, and their precise timing could not be determined. Consequently, changes in pursuit observed around report onset may partly reflect processes involved in preparing and executing the report, in addition to changes in perception. It is noteworthy that the gradual changes in pursuit direction observed at the group level may also reflect temporal variability across trials, and further single-trial analyses would be needed to establish whether perceptual transitions are accompanied by a genuinely gradual oculomotor reorganization. Finally, this was an instructed pursuit task rather than a free-viewing task: participants were explicitly asked to track the motion they perceived. The observed correspondence between pursuit and perceptual reports must therefore be interpreted in the context of this task requirement. Our results do not establish whether a similar correspondence would emerge spontaneously during free viewing, or how strongly the pursuit instruction contributed to the observed coupling between perception and action. Parisot et al. (2021) observed small pursuit-like movements correlated with the physical displacement of an ambiguous Necker cube even under fixation instructions, illustrating that fixation does not necessarily eliminate stimulus-related tracking. Comparing explicit pursuit, fixation, and free-viewing conditions would help establish how viewing instructions affect the correspondence observed here.

Future studies should examine these dynamics at the single-trial level and combine oculomotor measurements with computational models and neural recordings. Such approaches could clarify how sensory evidence, perceptual history, individual predispositions, and motor-system constraints interact to produce stable percepts and spontaneous transitions between competing interpretations.

## Conclusion

Taken together, these findings show that smooth pursuit reflects competing perceptual interpretations of an unchanged visual stimulus, while retaining its own directional biases. Time-resolved decoding revealed how this relationship evolved around reports of perceptual reversals, with a transient decrease in performance accompanying the redistribution of horizontal and vertical pursuit. By combining the Motion Grid with pursuit-based decoding, we move beyond predicting which direction an observer reports seeing to tracking how the relationship between eye movements and reported perception changes over time. This approach opens new possibilities for characterizing the dynamics of bistable perception through ongoing oculomotor behavior.

